# Local vs Global Effects of Schemas on Learning of New Object-Location Paired-Associates

**DOI:** 10.64898/2026.12.07.771970

**Authors:** Levan Bokeria, Dingrong Guo, Richard N. Henson

## Abstract

Schemas as prior knowledge structures have been known to facilitate learning of new information. Previous studies demonstrated this using experimentally induced schema consisting of object-location associations which act as a unified network and accelerate subsequent learning. However, an alternative explanation is that these learned associations do not form a network as a unified schema but act independently. Thus, instead of a global schema effect, faster learning of new information is explained by local effects of nearby previously learned associations, with other far away items of the purported schema being irrelevant. To address this, we present two pre-registered behavioural experiments where participants learned new object-location associations on 2D boards. The boards contained pre-existing objects as landmarks, acting as scaffolds (i.e. schemas) for learning. The to-be-learned associations were either near or far away from landmark items, while boards additionally varied by the number and stability of landmarks. Through confirmatory and exploratory analysis of location memory accuracy and learning rates, we show that acquisition of new associations is facilitated by nearby stable existing landmark items, with far-away items showing no additional beneficial effects. These results support an interpretation of previous studies whereby learned associations did not form interconnected schemas that globally facilitated subsequent learning, but each exerted influence on new information in their local neighbourhoods.

## Introduction

As we navigate and interact with the world, we encode incoming information and experiences as memories. Instead of being stored as isolated pieces of information, these memories get interrelated and form rich knowledge structures which have been characterised in the wider psychological and neuroscience literature under various terms such as semantic networks (A. M. Collins & Loftus, 1975; A. Collins & Quilliam, 1972; McClelland & Rumelhart, 1981), learning sets (Harlow, 1949), task models (Daw et al., 2005, 2011; Sutton & Barto, 1998), cognitive maps (Behrens et al., 2018; Peer et al., 2021) , and schemas (Bartlett, 1932; Piaget, 1926, 1952; Tulving, 1972). These structures in turn exert significant influence on subsequent perception, learning and behaviour. In particular, an extensive literature has demonstrated various facilitatory effects of schemas on learning of new information (e.g. Tse et al., 2007, 2011; van Buuren et al., 2014; van Kesteren et al., 2010, 2013; Wang et al., 2012; for reviews see van Kesteren et al., 2012; Fernández & Morris, 2018; Ghosh & Gilboa, 2014; Gilboa & Marlatte, 2017) . Here, we discuss the cognitive mechanisms underlying these processes, point out alternative explanation of existing data, and present two experiments that disambiguate between various proposals.

We define a schema as an interconnected network of associative knowledge structures, which in the case of a spatial schema, consists of typical locations of objects in relation to other objects (e.g., that a taxi company is often found near a train station in a city). Such schemas have been shown to accelerate learning. Specifically, incoming information consistent or *congruent* with an existing schema is learned and retained better than inconsistent or *incongruent* information (e.g. van Kesteren et al., 2020). This has been demonstrated in rodents in an influential study by Tse and colleagues (2007) . These authors taught rats flavour-place paired-associations (PAs) in a 2D arena, such that presence of a certain flavour predicted location of food in a particular sand-well (see Figure 1-A). In the *consistent* condition, the flavour-place PAs remained stable across training days (Figure 1-B). In the *inconsistent* condition, rats were trained on another set of PAs in a different 2D area in a different room, such that the flavour-place associations swapped every third training session. Although food locations remained stable, swapping of flavour-place pairings impaired establishment of a schema. During a crucial test day, the rats learned a new flavour-place association in each room, with the new PA being adjacent to one of the old food locations (Figure 1-B, panel “New-PA Learning”). The authors showed that, compared to the inconsistent condition, learning of the new PA was much faster in the consistent condition. This result has been interpreted as the consistent spatial relationships between previous associations providing a scaffold, or schema, that facilitates the learning of new associations.

**Figure 1.**
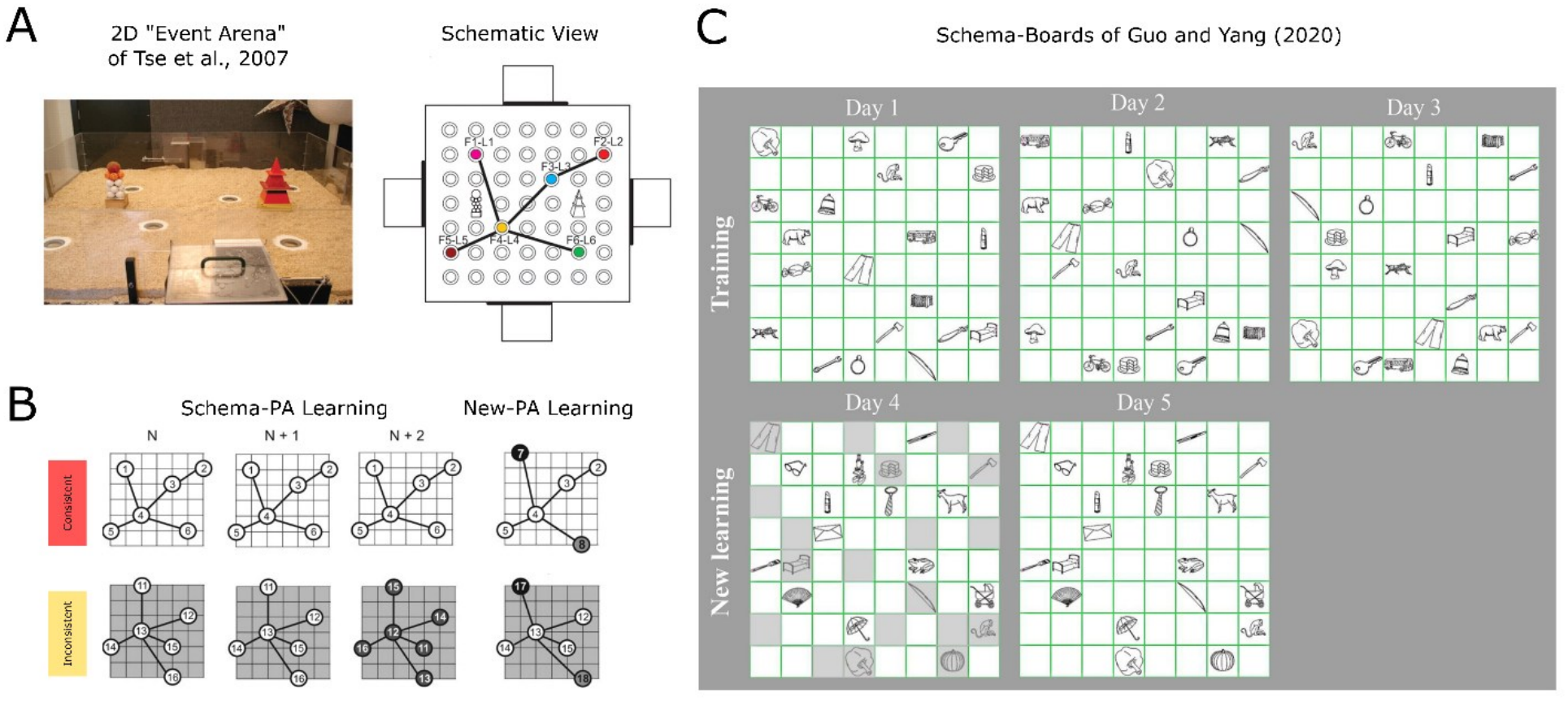
Schema paradigms of Tse et al. (2007) and Guo and Yang (2020). *Note*. (A) The schema task of Tse et al. (2007). Left: rats learned flavour-place associations in a 2D event arena comprising of sand-wells where food might be hidden and proximal and distal cues for orientation. Right: A schematic depiction of the event arena and associations between flavours (F1, F2, etc) and locations (L1, L2, etc). (B) The Schema-Learning and the New-PA Learning stages for the Consistent and Inconsistent schema groups. Note that at the New-PA Learning stage, locations of the New-PA sand-wells are adjacent to locations of previously learned PAs. (C) Example boards used by Guo and Yang (2020). PAs consisted of object-location associations on 8x8 boards. In the Schema-Consistent condition (not shown here), these associations remained stable across days, while in the Schema-Inconsistent condition, the objects swapped locations at the beginning of each training day. At the New Learning stage, participants learned 12 new-PAs together with 8 old-PAs. Grey squares denote locations of old-PAs (not greyed out during the actual experiment). Panels (A) and (B) adapted from Tse et al. (2007). Reprinted with permission from AAAS. Panel (C) from Guo and Yang (2020). Reprinted with permission from John Wiley and Sons.

However, it is not clear whether, in the Tse et al. (2007) paradigm, the schema-defining PAs acted as a unified global network to influence learning, or whether each PA was encoded independently, and only facilitated the local learning of a new PA that happened to be nearby. Indeed, the new PAs that the rats learned in each room were directly adjacent to old PA locations, making it impossible to disentangle such “global” versus “local” influence of schema elements.

The same shortcoming applies to studies that have adapted the paired-associates learning task for humans. In one such recent adaptation, Guo and Yang (2020) taught their participants associations between pictures of objects and their locations on a 2D grid board on a computer screen (Figure 1-C). In the consistent schema condition, the object-location PAs remained stable across training days, whereas in the inconsistent condition, the locations where objects would appear remained the same, but object-location mappings would shuffle at the start of each training day. The authors found that, during a subsequent new PA learning stage, the new PAs were learned better on the consistent boards than on the inconsistent ones, demonstrating the facilitatory effect of schemas on new learning. As with Tse et al. (2007), every new PA in Guo and Yang’s paradigm was adjacent to an old PA location, making it impossible to disentangle a local facilitatory effect of independently encoded old PAs, from the global influence of the interconnected network of old PAs.

We designed an experiment where we directly manipulated whether the to-be-learned PAs were adjacent to a neighbouring schema item, or far from it. Participants learned locations of hidden objects (the *New-PAs*) on boards consisting of 12x12 grids (Figure 2). Five within-participant learning conditions allowed us to disentangle global versus local influences, as well as test for various other hypotheses as outlined below.

**Figure 2.**
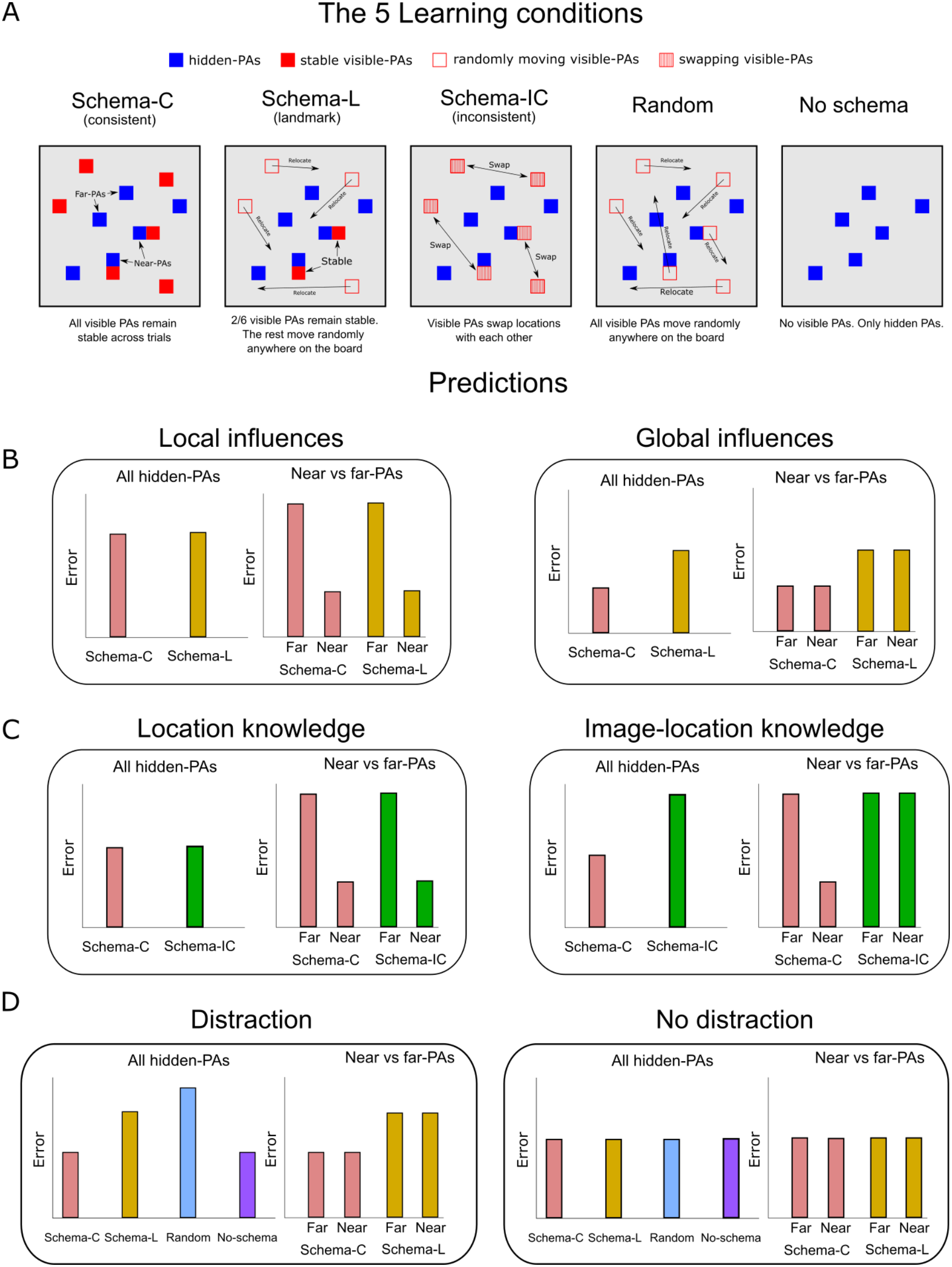
Experiment 1 Learning conditions and predictions. *Note*. (A) There were 5 within-participant conditions, where participants had to find 6 New-PAs on a board. The conditions differed based on whether the Existing-PAs remained stable, swapped places, or moved randomly anywhere on the board across trials. (B) Predictions for the “local vs global” hypotheses. Under the “local influence” hypothesis, we expected no overall difference between Schema-C and Schema-L and a difference between the Near-PAs and Far-PAs within the Schema-C condition. Under the “global influence” hypothesis, Schema-C would outperform Schema-L overall, while there would be no difference between Near-PAs and Far-PAs. (C) Predictions for the “location knowledge” hypothesis. If knowledge of stable locations in the Schema-IC condition is enough to benefit learning, we expected equal overall performance in Schema-C and Schema-IC, and a Near-PA versus Far-PA difference for both conditions. If object-location stability is necessary, however, we expected Schema-C to outperform Schema-IC, while Near-PAs would outperform Far-PAs in Schema-C only. (D) Predictions for the “distraction” hypothesis. Distraction would not impair learning in the Schema-C and the No-Schema conditions, while affecting the Random condition worse than the Schema-L condition. If distraction was not a factor, we expected no difference between the overall learning in any of the conditions. Regardless of the effects of distraction, we predicted no difference between the Near-PAs and the Far-PAs in Schema-C or Schema-L. Note that real data might, of course, be a combination of several such predictions, if more than one such factor is at play.

### The local versus global influence of associative elements

In every learning condition, participants had to find 6 New-PAs on a board through trial and error. In the consistent schema (*Schema-C*) condition, the board also contained 6 *Existing-PAs*, which were displayed on the board at the beginning of each trial (Figure 2-A). These Existing-PAs remained in consistent locations throughout training, being directly available for the participants as landmarks to scaffold learning of the New-PA locations. Thus, unlike previous studies, our paradigm had no separate schema-learning stage; instead, the Existing-PAs were present throughout, as a stable knowledge structure, i.e. as a schema. To test the “local versus global” hypothesis, some of the New-PAs (called *Near-PAs*), were located directly adjacent to some of the Existing-PAs, while others (*Far-PAs*) did not have any nearby Existing-PAs (Figure 2-A). If New-PA learning is facilitated by local influences of such individual “landmarks” (i.e. individual Existing-PAs), then Near-PAs should be learned better than Far-PAs. This Near versus Far-PA comparison within the Schema-C condition formed the first of the two primary contrasts in our experiment.

Even if Near-PAs are learned better than Far-PAs in the Schema-C condition due to local influence of nearby Existing-PAs, it is possible that Far-PAs still exert some beneficial effect from a distance. To test this, we added a third condition – the *Schema-Landmark* (*Schema-L*) condition – in which two of the six Existing-PAs remained stable (i.e. acted as landmarks) whereas the remaining four moved randomly anywhere on the board (Figure 2-A). As with the Schema-C condition, the Schema-L condition had two New-PAs that were Near-PAs, being adjacent to the two Landmark-PAs. If the Far Existing-PAs in Schema-C that remain stable across trials have some beneficial effect at a distance, the Schema-C Near-PAs should be learned better than the Schema-L Near-PAs. If, on the other hand, the local influence hypothesis is true, and only the nearby Existing-PAs facilitate learning, the Near-PAs in Schema-L condition should be learned as well as Near-PAs in Schema-C. This comparison of Near-PAs in the Schema-C and Schema-L conditions formed our second primary contrast for this study.

### The location knowledge hypothesis

Apart from the two main contrasts outlined above, we examined several secondary hypotheses. Similar to previous schema studies, we included a *Schema-Inconsistent* (*Schema-IC*) condition, where the locations of Existing-PAs remained stable across trials, but all the objects swapped places with each other on every trial (Figure 2-A). Despite the swapping, participants could develop a *location knowledge*, where they remember the location of the objects, abstracted away from the objects themselves, and use this to scaffold learning of New-PAs. This location knowledge might be just as effective as the object*-location knowledge* in the Schema-C condition. We thus compared overall learning in Schema-C and Schema-IC conditions. We also compared Near versus Far-PA learning within the Schema-IC condition. Even if schemas are locations only, we could thus examine whether knowledge of spatial relationships between these locations helped both Near and Far-PA learning, or whether each location knowledge was encoded independently (so not really a schema) and helped only Near-PA learning.

### The distraction hypothesis

Given that in our paradigm, the Existing-PAs appear at the beginning of every trial, it is possible that random relocation of PAs across trials might lead to distraction and hinder learning. To test for such a *distraction hypothesis*, we included two final learning conditions (Figure 2-A). In the *Random* condition, all the Existing-PAs moved randomly anywhere on the board on each trial. In the *No-Schema* condition, no Existing-PAs were present, and participants only learned locations of the New-PAs. If randomly moving Existing-PAs on every trial have a distracting effect, the Random condition should lead to worse performance than the No-Schema condition. Note that comparison of Random and No-Schema conditions was not part of our pre-registered secondary analysis, but is particularly suited for testing the distraction hypothesis^1^. Additionally, comparison of learning of Far-PAs in the No-Schema condition to that of Far-PAs in the Schema-C condition allowed us to cleanly examine any beneficial effects that far-away Existing-PAs could have on learning of New-PAs in the Schema-C condition. This exploratory analysis was also not part of our initial pre-registration, but allowed a test for our local landmark hypothesis in the absence of any distractions from randomly moving Existing-PAs.

Panels B-D of Figure 2 present the predictions for the three hypotheses outlined above (across the 5 conditions in Figure 2-A, and the Near versus Far comparison within each condition). If the “local influence” hypothesis is correct, we expected that Near-PAs would be learned better than Far-PAs within the Schema-C condition, and Near-PAs of Schema-C would be equal to Near-PAs of Schema-L. If the “location knowledge” hypothesis is true, performance in Schema-IC will be comparable to Schema-C, and Schema-IC will also show a Near-Far advantage for the New-PAs. Finally, if the “distraction hypothesis” is correct, we would expect performance in the Random condition to be worse than the No-Schema condition. Of course, it is possible that more than one factor is at play (i.e. more than one hypothesis is true), in which case the data might be a combination of several such predictions.

## Experiment 1

### Methods

#### Participants

86 healthy young adult participants were recruited (41 females) from the prolific.co platform, aged 18-40 (M = 30.14, SD = 6.16), and paid £6/hour for their time, according to the Cambridge Psychology Research Ethics Committee protocol PRE.2020.018. Of these, 65 (34 females, 30 males) aged 19-40 (M = 30.39, SD = 6.22) passed the final quality and performance checks (see the <u>Quality checks</u> Section below) to be included in the data analysis. One participant that passed the QC checks withdrew their age and gender information from prolific.co.

#### Stimuli

We used a 2D board consisting of a grid of 12x12 locations in which objects could be placed to form object-location paired-associates (PAs). Unlike the previous human schema paradigms (Guo & Yang, 2020, 2022; Van Buuren et al., 2014), no grid lines were shown, in order to minimize the use of explicit verbal strategies in encoding PAs based on rows and columns.

For the PAs, pictures of objects were chosen from a bank of standardized stimuli (Brodeur et al., 2014), and consisted of everyday household items, animals, plants and various man-made objects. The objects were filtered to have high familiarity (with the parameter “Familiarity Mean” > 4) according to the mean familiarity ratings provided by Brodeur et al.

#### Task design and procedure

There were five within-participant learning conditions, each containing a square board (Figure 2-A). The colour of the board was different for each learning condition. Each board had 6 New-PAs that the participants had to find through trial-and-error. The arrangement of New-PAs differed across the boards, and the arrangement-to-condition assignment was counterbalanced across participants (see below).

Four of the learning conditions additionally involved presence of 6 Existing-PAs on the boards, which acted as landmarks or a schema that could be used for learning New-PA locations. The fifth, No-Schema condition had no Existing-PAs.

##### Trial structure

Instead of having a separate schema-learning stage as in previous human schema tasks (Guo & Yang, 2020, 2022; Van Buuren et al., 2014), the participants directly saw the 6 Existing-PAs at the beginning of each trial (Figure 3-C). On each trial, the Existing-PAs were displayed on the board for 2 seconds (for the No-Schema condition, only an empty board was shown). Then, the board disappeared, and a prompt object appeared for 500ms indicating which of the 6 New-PAs to find on that trial. Following this, an empty board reappeared without Existing-PAs and the participants indicated the location of the prompted New-PA with a mouse click. The response window was 3 seconds. Following a response (or after maximum time had elapsed), the New-PA of that trial and all six Existing-PAs appeared on the board, along with feedback on accuracy (correct versus incorrect versus missed trial). Following an ITI of 500ms, the next trial began.

**Figure 3.**
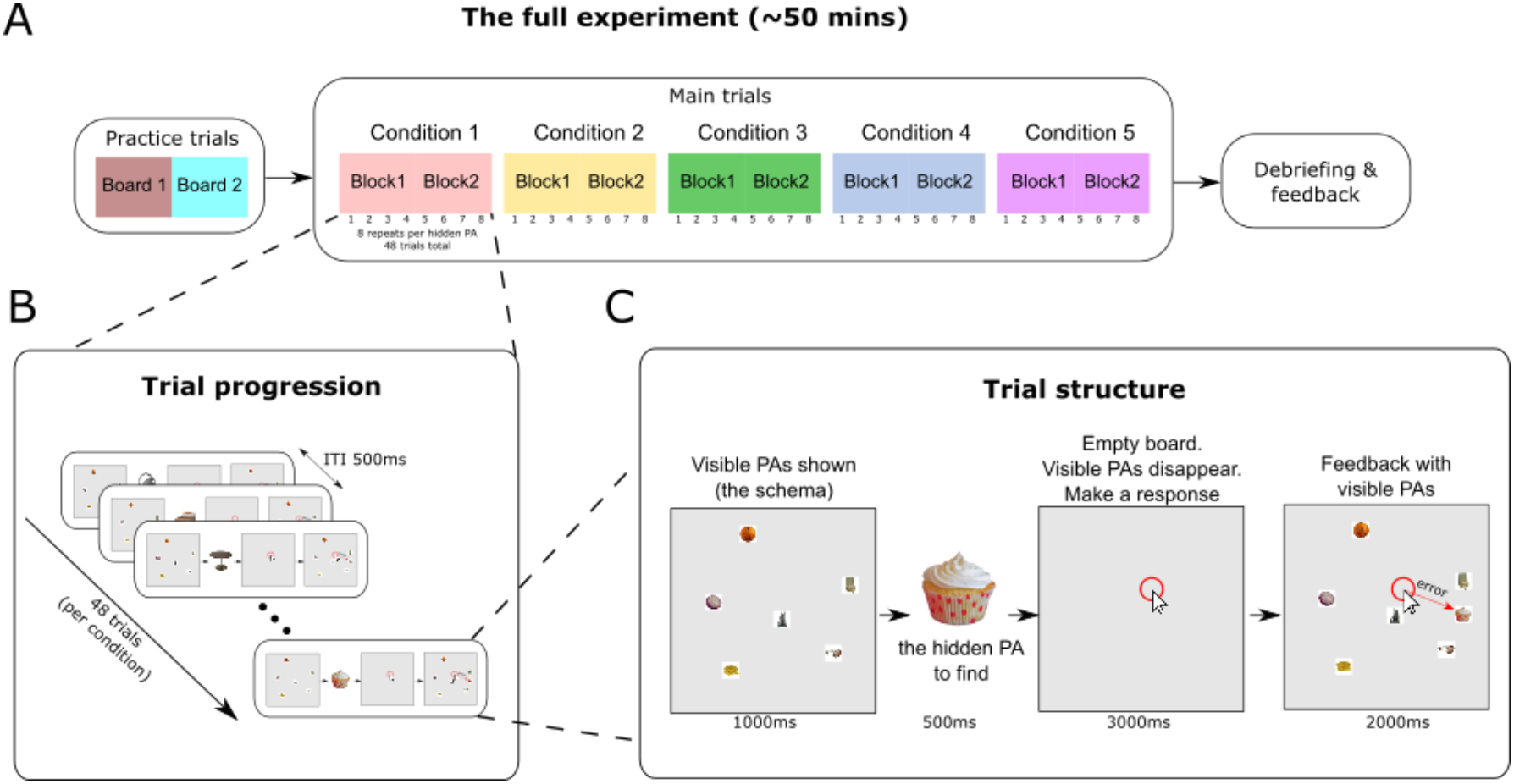
Experiment 1 design, trial progression and trial structure. *Note*. (A) Participants started with two practice rounds. During the main trials, participants progressed through 5 learning conditions, each broken up into two learning blocks. Each New-PA was repeated 8 times within a condition. Finally, a feedback survey was given with debriefing. (B) Trial progression. Total of 48 trials occurred within each learning condition, with an ITI of 500ms. (C) Trial structure. Participants started by seeing the board with the Existing-PAs (or no PAs if in the No-Schema condition). Then, the board disappeared and one of the New-PA objects appeared as a target for that trial. Following this, an empty board appeared, and participants made a response using a mouse. Finally, feedback was given by displaying the correct location of the New-PA and all the other Existing-PAs.

On each trial, the location of the board itself was randomly varied within a central area, to avoid the participants using, for example, dirt marks on their computer screens as alternative landmarks.

Each New-PA trial was repeated eight times, resulting in 48 trials for each condition broken up over two learning blocks (Figure 3 panels A and B). A small break was given between the blocks and between the learning conditions.

##### Learning conditions

The New-PAs remained at consistent locations on the 5 boards throughout the experiment. The 5 learning conditions differed in the stability of the Existing-PAs:

1. Schema-Consistent (Schema-C) condition: the 6 Existing-PAs remained located at the same spot on the board across trials.
2. Schema-Landmark (Schema-L): Across trials, 4 of the 6 Existing-PAs randomly relocated anywhere on the board, while 2 of them always remained stable.
3. Schema-inconsistent (Schema-IC): Across trials, the Existing-PAs appeared at the same 6 locations on the board, but swapped places with each other on every trial.
4. Random: On each trial, all 6 of the Existing-PAs moved to new locations anywhere on the board.
5. No-schema: No Existing-PAs were on the board. The participants learned the locations of the New-PAs only.

Prior to the beginning of each learning condition, the participants were given instructions which showed the empty board, followed by all 12 visible and New-PAs, and were asked to name all of the PAs in a text box. For the No-schema condition, the participants named only the 6 New-PA objects. The participants were not told which condition they were in, i.e. whether the Existing-PAs would remain stable or not across trials.

##### PA arrangements

There were 5 pairs of arrangements of the visible and New-PAs: A, B, C, D, and E. All arrangements had New- and Existing-PA locations that were at least 1 row and column away from the borders of the board (since piloting showed that participants found objects adjacent to the border much easier). The assignment of learning conditions (1 through 5, as described above) and PA-arrangements (A through E) is shown by an example sequence of participants P1-P5:

P1 A1 B2 C3 D4 E5

P2 A2 B3 C4 D5 E1

P3 A3 B4 C5 D1 E2

P4 A4 B5 C1 D2 E3

P5 A5 B1 C2 D3 E4

Thus, while the order of conditions was rotated across participants, the order of PA-arrangements was fixed, such that the assignment of PA-arrangement to condition was rotated across participants.

##### Near versus Far-PAs

For the Schema-C and Schema-L conditions, 2 of the New-PAs (called *Near-PAs*) were located adjacent to Existing-PAs that remained stable across trials (Figure 2-A). These 2 New Near-PAs had 2 corresponding New *Far-PAs*, which were equally distant from the border of the board but which had no adjacent Existing-PAs.

##### Practice trials

Before the 5 learning conditions, participants did 2 rounds of practice trials with 2 different boards. On each board, the participants had to find 3 New-PAs, each repeated twice. The first board contained 6 Existing-PAs which remained stable across all trials. Afterwards, the participants were told that some of the boards in the real experiment will have Existing-PAs that move around (such as in the Schema-L or Random condition), while others stay stable, and that they will now do practice trials with such a board. The second board involved 2 stable Existing-PAs with 4 moving randomly across the 6 trials. At the end of each practice round, the participants had an option to re-read instructions and re-do the practice trials.

##### Feedback and debriefing

At the end of the experiment, the participants were asked whether they noticed the differences between the five learning conditions, whether the Existing-PAs helped or hindered them in learning the New-PA locations, and whether they had any additional feedback.

#### Quality checks

The participants were recruited from prolific.co with the following pre-screening criteria:

- Current country of residence: UK or Ireland.
- Age: 18-40
- Fluent languages: English
- Vision: normal or corrected-to-normal
- Approval rate on prolific: minimum 95%
- Minimum number of previous submissions: 2

A participant was excluded from data analysis if they failed any of the following post-experiment QC screenings:

- Every page of the instructions was looked at for at least 1 second.
- For each condition, total number of missed trials OR trials with RT < 350ms were not more than 20%.
- Instructions were understood and followed, as indicated in the feedback forms.
- No technical errors interfered with the study, as indicated in the feedback forms. Additionally, we used the following performance-based exclusion criteria:
- To check performance within each participant was above chance, a participant was excluded if the overall accuracy in the 2^nd^ block across all conditions was below the 95^th^ percentile of their participant-specific permutation-based null distribution of accuracy scores. Such distribution was computed by randomizing the mapping between the “correct response label” on each trial (i.e. which New-PA was prompted to be found) and the participant responses. The 120 “correct response labels” were shuffled while keeping the participant responses unchanged, which maintained any biases or trial-to-trial response-dependencies in participants’ data. Mean accuracy was computed for each such permutation. A total of 10,000 permutations was performed for each participant.
- To check performance of a participant relative to all participants, we used a standard non-parametric exclusion criterion based on the first and third quartiles (Q1 and Q3) and the interquartile range (IQR). A participant was excluded if the mean accuracy in the 2^nd^ block, averaged across all the conditions, was above the Q3 + 1.5xIQR or below Q1 - 1.5xIQR of group data.

#### Data analysis

The preregistration document specifying our experimental manipulations, planned primary and secondary analyses and power calculation can be found here: https://osf.io/2znw5. Any deviations from the preregistered plans are explained below.

We used Matlab R2020a (www.mathworks.com) and R RStudio (http://www.rstudio.com/) with R statistical software (R Core Team, 2022) for data preprocessing and analysis.

##### Dependent variables

On each trial, we captured the Euclidean error between the mouse click and the centre of the New-PA location. The main dependent variable for each learning condition was the average Block 2 accuracy, which was computed separately for all New-PAs, the Near-PAs, and the Far-PAs. Data were log transformed for normalization purposes.

As a secondary dependent variable, we estimated the learning rate per condition per participant, by fitting an exponential function to the average error on all 8 repetitions of the New-PAs (averaged across the 6 New-PAs). We fit a 2-parameter and a 3-parameter model as described below, and used the AIC criterion to determine the winning model.

- The 3-parameter model formula: *y* = *b* ∗ (*e*^−*c*∗(*t*−1)^ − 1) + *a* , where *y* is the Euclidean error as above, *t* is the trial number, *c* is the learning rate, *(a – b)* is the asymptote (e.g, motor error even when participants know exactly where an associate is), and *a* is the intercept (when *t=1)*.
- The 2-parameter model formula: *y* = *a* ∗ *e*^−*c*∗(*t*−1)^, where *y* is the error, *t* is the trial number, *c* is the learning rate, and *a* is the intercept.
- *a* and *(a* – *b)* were bounded between 0 and maximum possible error on the board. No bounds were be applied to the learning rate *c*.
- In cases where the learning rate *c* for a participant was below Q1 – 1.5xIQR or above Q3 + 1.5xIQR for group data for that learning condition, it was classified as an outlier and was replaced by the average learning rate for that learning condition.
- If a participant missed trials such that no data point could be calculated for the 1^st^ repetition of the PAs, the participant’s data were excluded.

##### Predicted outcomes and planned contrasts

Predictions for each of the three hypothesis we tested are presented in Figure 2 B and D. Our main hypothesis concerned the “local versus global” influence of elements, with the “location knowledge” and the “distraction hypotheses” as secondary comparisons.

###### The local versus global influence hypothesis

We hypothesized that if individual schema elements (i.e. the Existing-PAs) only have a local influence - that is no global network of connected knowledge exists - then:

- In the Schema-C condition, learning of the Near-PAs will be faster and better than Far-PAs, i.e. error will be smaller in Block 2.
- Performance on Schema-C Near-PAs will be similar to that for Schema-L Near-PAs.

Whereas, if schemas exist as interconnected knowledge structures and globally influence learning, then:

- In the Schema-C condition, Near and Far-PAs will have similar performance.
- Schema-C Near-PAs will be learned better than Schema-L Near-PAs.

Therefore, we ran the following two contrasts:

1. Contrast 1: within Schema-C, Near-PA versus Far-PAs.
2. Contrast 2: Schema-C Near-PAs versus Schema-L Near-PAs.

The difference scores for Contrast 1 were subjected to a Bayesian one-sided, one-sample t-test, whereas we used a two-sided test for Contrast 2 in order to more appropriately support a possible absence of an effect^2^.

###### The location knowledge hypothesis

The participants might extract a location knowledge in the Schema-IC condition, realising that the locations on the board remain stable even if objects swap places. Such a schema might be enough to facilitate learning, in which case performance in Schema-IC would be comparable to Schema-C, and Schema-IC should display the Near versus Far-PA advantage. Thus, the two contrasts of overall performance in Schema-C vs Schema-IC and Near-PA vs Far-PA within Schema-IC, formed secondary comparisons for our experiment.

###### The distraction hypothesis

To test if randomly moving Existing-PAs on every trial might interfere with New-PA learning, we compared overall learning in the Random condition to the No-Schema condition^3^.

###### Statistical analysis

We employed Bayes Factors to quantify evidence in support of the null (H0) and alternative (H1) hypotheses (Dienes, 2016):

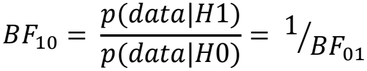

where BF_10_ is the Bayes Factor in support of the alternative over the null, and BF_01_ is the evidence in support of the null over the alternative. To calculate this ratio of likelihoods, we used *objective priors* for H1 and H0. For performing a t-test, we used the *ttestBF* function in the R BayesFactor package (Morey & Rouder, 2021), with the default *JSZ* prior corresponding to the *rscale* parameter of 2/√2. We adopted the conventions of (Jeffreys, 1998; Kass & Raftery, 1995; Quent, 2021), to interpret Bayes Factors, i.e., BF greater than 3 provides anecdotal evidence, greater than 6 provides moderate evidence, while greater than 10 provides strong evidence.

Effect sizes are reported in terms of Cohen’s d.

### Sample size and power calculation

To determine the data collection procedure for ensuring adequate power for our experiments, we used a variation of efficient data acquisition methods developed within Bayesian statistical framework (Schönbrodt & Wagenmakers, 2018) called *Bayesian sequential designs with maximal N*.

In such designs, data acquisition starts with an initial batch, from which a BF is estimated. If either BF10 or BF01 already exceed a predetermined threshold (i.e. the “stopping criteria”), then data collection is stopped. Otherwise, another batch of participants of size *n* is collected, and the (pooled) BFs are checked again. This continues until either one of the BFs exceeds a threshold, or until the maximum number of participants is reached. Parameters such as the initial number of participants, size of additional batches, thresholds for BF10 and BF01, and the maximum *N* are predetermined before data collection (and here, pre-registered on OSF).

To calculate “power” for correctly supporting a hypothesis, 10,000 simulations were performed using the specific sequential design with pre-set parameters, with each simulation representing a hypothetical experiment. For each simulation, an initial group of data points were sampled from a distribution corresponding to the assumed effect size (d = 0 for the null hypothesis; d > 0 for the alternative hypothesis) and BFs checked. If pre-specified BF thresholds were exceeded, data collection stopped, and the outcome was recorded as either supporting the hypothesis or not. Otherwise, an additional batch of n data points were drawn from the same underlying distribution, and the BFs recalculated on the combined data. For each simulation, this continued until the BF thresholds were exceeded, or until the maximum N is reached. The “power” of this procedure to correctly support the hypothesis (H1 when a true effect exists or H0 when no such effect exists) is the percentage of such simulations that resulted in BF10 exceeding the threshold.

For our experiment, the initial starting *n* was set to 20 participants. The stopping criteria for data acquisition were based on the two main contrasts for testing local versus global effects:

1. Contrast 1: Near- versus Far-PAs within Schema-C.
2. Contrast 2: Schema-C Near-PAs versus Schema-L Near-PAs.

If for both contrasts, the BFs exceeded the threshold of 6 (whether in support of H0 or H1), we stopped data collection. Batch size was set to 15, while maximum N was set to 110 valid participants for resource reasons. With this maximum of N, “power” was simulated for supporting one of the two following possibilities:

1. Scenario 1: existence of true medium sized effect (Cohen’s d_1_ = 0.5) for Contrast 1 and no effect (d_2_ = 0) for Contrast 2. This would support the “local influence” hypothesis.
2. Scenario 2: no effect for Contrast 1 (d_1_ = 0), and a medium sized effect for Contrast 2 (d_2_ = 0.5).

This would support the “global influence” hypothesis.

Table 1 below illustrates the frequencies of various outcomes from the simulations for Scenario 1, i.e. when d_1_ = 0.5 and d_2_ = 0:

**Table 1.** Bayes Factor decision outcomes for 10,000 simulations under Scenario 1, i.e. when d_1_ = 0.5 and d_2_ = 0.

| **For Contrast 1 supports:** | **For Contrast 2 supports:** | **Percent of simulations:** |
|---|---|---|
| **H1** | H0 | 78.7% |
| **H1** | Undecided | 18.9% |
| **H1** | H1 | 1.69% |
| **Undecided** | H0 | 0.36% |
| **H0** | H0 | 0.19% |
| **Undecided** | Undecided | 0.19% |
| **H0** | H1 | 0.01% |
| **H0** | Undecided | <0.01% |
| **Undecided** | H1 | <0.01% |
| **Total:** |  | 100% |

Thus, our procedure had close to the conventional 80% power (78.7%) to correctly support H1 for Contrast 1 when d_1_ = 0.5 and to correctly support H0 for Contrast 2 when d_2_ = 0. Note that since the two scenarios above are symmetrical, the procedure analogously had the same power to support H0 for Contrast 1 when d_1_ = 0 and H1 for Contrast 2 when d_2_ = 0.5.

## Results

After acquiring a total of 65 valid participants, we reached the BF thresholds for both of our primary contrasts testing the local versus global effects. For Contrast 1, Near-PAs were better learned than Far-PAs within the Schema-C condition (BF10 > 4.82 x10^3^), supporting a local effect. However, for Contrast 2, Near-PAs were better learned in the Schema-C condition than Schema-L condition, supporting an additional global effect (BF10 > 16.5). For a more complete description, including tests of our secondary hypotheses, we unpack the results below.

Analyses of learning rates corroborated the results with the Block 2 error variable, and are reported as supplementary material in the Appendix.

### Analysis across all New-PAs

Figure 4-A below shows learning (i.e. decrease in error) over all 6 New-PAs in all 5 learning conditions, indicating that the participants successfully learned the task in all conditions.

**Figure 4.**
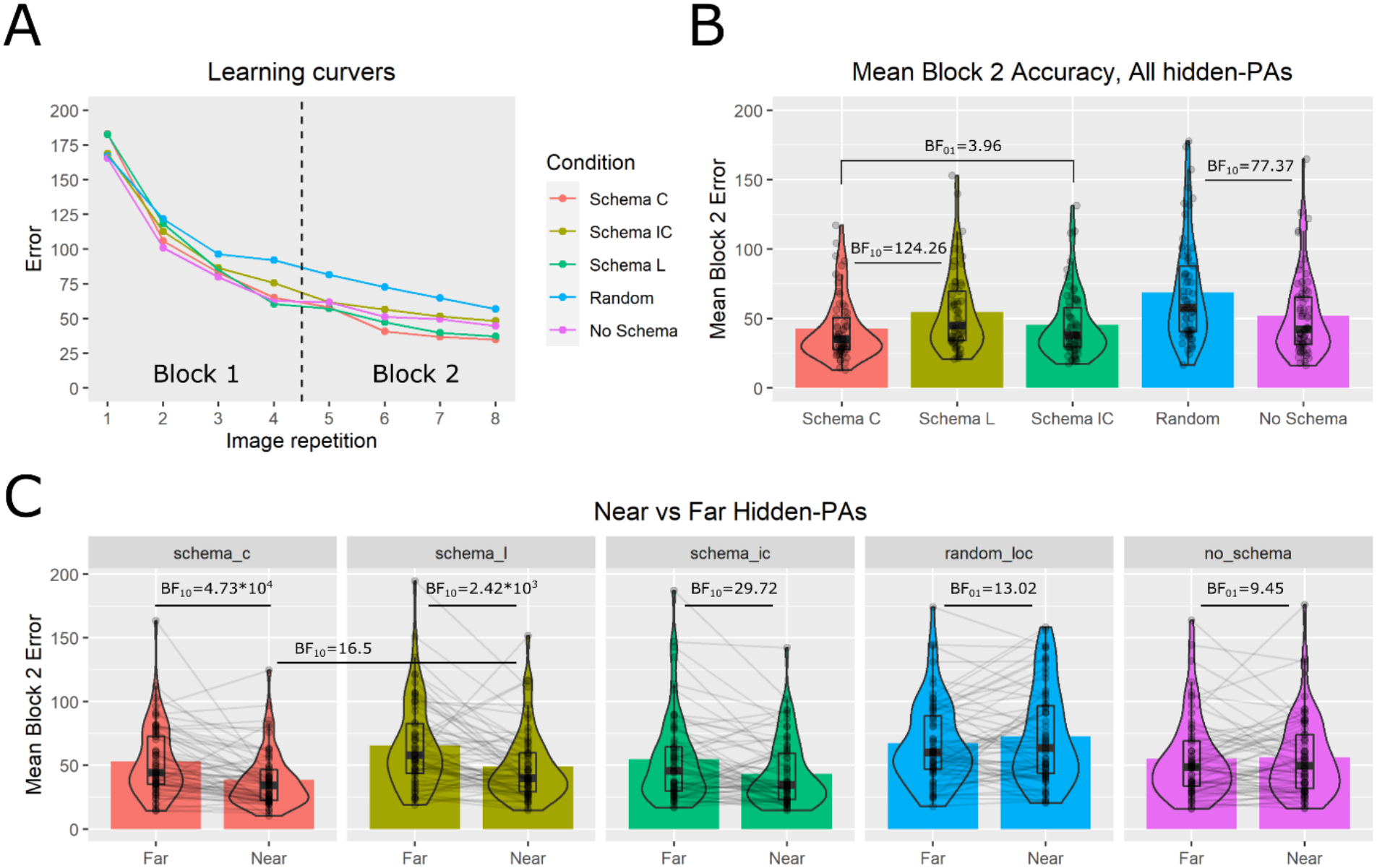
Experiment 1 results (compare Figure 2 for predictions). *Note*. (A) Averaging learning over all New-PAs and all participants showed a steady decrease in error in all conditions. (B) Average Block 2 error across all New-PAs for each condition. Height of the bars represent within-group mean error. Schema-C outperformed Schema-L, as predicted by the “local influence” hypothesis. Schema-C showed no difference from Schema-IC, as predicted by the “location knowledge” hypothesis. No-Schema outperformed Random, as predicted by the “distraction” hypothesis. (C) Near- versus Far-PA comparison within each condition. Schema-C, Schema-L and Schema-IC all showed advantage for Near-PAs, indicating that being located adjacent to a landmark had a beneficial effect on learning. This pattern is consistent with predictions of the “local influence” hypothesis and “location knowledge” hypothesis. However, Near-PAs of Schema-C outperformed Near-PAs of Schema-L, which is predicted by both the “global influence” hypothesis and the “distraction” hypothesis.

Figure 4-B depicts mean Block 2 error over all New-PAs for all conditions. Schema-C was superior to Schema-L (BF10 = 124.26, d = 0.49), arguing that the distant stable Existing-PAs in the Schema-C condition could have still had a facilitatory effect on learning, supporting the global influence hypothesis. However, we also found a significant distraction effect, with the No-Schema condition outperforming the Random condition (BF10 = 77.37, d = 0.47), meaning that randomly moving Existing-PAs had a negative effect on learning. This was corroborated with participant feedback, reporting such a distraction from moving PAs. Importantly, similar distraction effect could have played a role in the Schema-L condition, meaning that the Schema-C versus Schema-L difference could be due to such distraction instead of a facilitatory effect of the far-away stable Existing-PAs in the Schema-C condition. We try to disentangle this in the next experiment.

Schema-C also outperformed other conditions (Schema-C versus Random BF10 = 5.51x10^5^, d = 0.79; Schema-C versus No-Schema BF10 = 37.75, d = 0.44), except for the Schema-IC condition (BF01 = 3.96, d = 0.14). Thus, presence of stable landmarks aided learning, whether these landmarks were object-location associations (Schema-C) or just locations (Schema-IC).

### Near versus Far-PA analysis

Figure 4-C shows performance separately for the Near- and Far-PAs in each condition. As expected, Schema-C and Schema-L conditions showed large advantages for Near-PAs (BF10 = 4.73 x10^4^, d = 0.68, and BF10 = 2.42 x10^3^, d = 0.58, respectively), but so did the Schema-IC condition (BF10 = 29.72, d = 0.4), indicating again that mere location stability was sufficient to exert an effect. As expected, Random and No-Schema conditions showed no differences for Near- versus Far-PAs (BF01 = 13.02, d = 0.11, and BF01 = 9.45, d = 0.04, respectively), as no stable landmarks were present (and demonstrating no confounding difference between Near and Far-PAs in terms of their locations). These results are in accordance with the local influence hypothesis, showing significant benefits of being nearby a stable landmark in Schema-C and Schema-L conditions.

However, contrary to the local influence hypothesis, we found that the Near-PAs in Schema-C were learned better than those in Schema-L (BF10 = 16.51, d = 0.41), consistent with the global influence hypothesis that distant stable landmarks might still exert positive influence on the two Near-New-PAs in Schema-C. However, given the analysis of all New-PAs above, an alternative reason for this difference could be the distracting effect of randomly moving Existing-PAs in the Schema-L condition.

Instead of contrasting Schema-C versus Schema-L, which is confounded by distraction, one could compare performance between Schema-C and No-Schema for Near and Far-PAs separately, to capture any local or global effects in absence of distraction^4^. If the Near-PAs of Schema-C outperform Near-PAs of No-Schema (which had no adjacent landmarks), this could be due to the local effects of adjacent Existing-PAs, but also additional distant effects of the far-away Existing-PAs in the Schema-C condition. However, if at the same time, we find no difference between Far-PAs in the Schema-C condition versus the Far-PAs of the No-Schema condition, this would exclude any beneficial distal effects of far-away Existing-PAs in the Schema-C condition. We found no difference between the Far-PAs of Schema-C versus No-Schema (BF01 = 6.77, d = 0.05), but extreme support for Schema-C Near-PAs outperforming No-Schema Near-PAs (BF10 > 10.51x10^3^, d = 0.66). This exploratory analysis supports the local influence hypothesis, while not being confounded by distraction effects, arguing that learning is enhanced by the presence of local landmarks, but that more distal landmarks have no beneficial effects.

## Discussion

In accordance with the local influence hypothesis, Experiment 1 confirmed our a priori expectation that in the Schema-C condition, those New-PAs that had a stable neighbouring Existing-PA were learned better than those without a stable neighbouring Existing-PA. However, the second prediction of the local influence hypothesis was refuted: we did not find that Schema-C Near-PAs were learned comparably to those in the Schema-L condition, but rather that they were learned better in the Schema-C condition. One explanation for this is that an additional global effect in the Schema-C condition, i.e. the presence of four other stable PAs, even if far from the Near-PAs being learned, additionally helped memory in the Schema-C condition (e.g., through an abstract schema that encoded locations of Existing-PAs relative to each other). However, there is an alternative explanation for this second finding: the movement of the other four Existing-PAs in the Schema-L condition was distracting to participants, impeding their learning. This was corroborated by feedback from the participants, and further supported by the additional finding of worse performance in the Random condition, which had 6 randomly changing Existing-PAs, than in the No-schema condition, which did not have any Existing-PAs. Thus, according to this alternative “distraction” hypothesis, Schema-C and Schema-L differ not only in possible stronger global schema structure (6 stable Existing-PAs for Schema-C versus only 2 in Schema-L), but also in the number of randomly moving items (0 random Existing-PAs in Schema-C versus 4 in Schema-L).

Thus, our pre-registered analyses could not confirm presence or absence of global effects. However, in an exploratory comparison, we tested for global effects without confounding effects of distraction by separately comparing the Near and Far-PAs of the Schema-C condition to those of the No-Schema condition. We found no difference between these conditions for the Far-PAs, arguing against any distal effects of stable Existing-PAs, while at the same time we found strong evidence for the Near-PAs of the Schema-C condition outperforming those in the No-Schema condition, arguing in support of local benefit of landmarks. Given the exploratory nature of this result, we pre-registered Experiment 2 to confirm the presence or absence of the two potential influences on learning: global influences versus distraction.

Through our secondary analysis, we also compared overall performance in the Schema-C versus Schema-IC condition, expecting the former to outperform the latter. Although the Bayes Factor in support for the null did not exceed the threshold of 6, the data suggested no difference between these two conditions. Furthermore, Schema-IC condition also displayed the local facilitatory effect on learning of New-PAs. It appears that simply having stable locations for Existing-PA objects is enough to allow them to become landmarks, even if objects at those locations swap places on every trial. This contrasts with previous schema experiments (Guo & Yang, 2020; Tse et al., 2007; Van Buuren et al., 2014), where Schema-C was consistently found to be superior to Schema-IC. This discrepancy likely reflects one or more important differences in design between our paradigm and previous paradigms. For example, we had no separate schema learning stage – our participants saw the Existing-PA structure at the beginning of each trial – which may be sufficient to learn the locations, but not be sufficient to learn the associated objects, which may require more prolonged training (we return to this in the General Discussion).

### Experiment 2

In the second experiment, we attempted to confirm the absence of global facilitatory effects of stable schema elements (i.e. fixed Existing-PAs) and the distracting effects of randomly moving Existing-PAs. Additionally, we tried to replicate the Near versus Far finding of the Schema-C condition from Experiment 1. As in Experiment 1, participants had to find 6 New-PAs on different boards. We designed four learning conditions, depicted on Figure 5-A.

**Figure 5.**
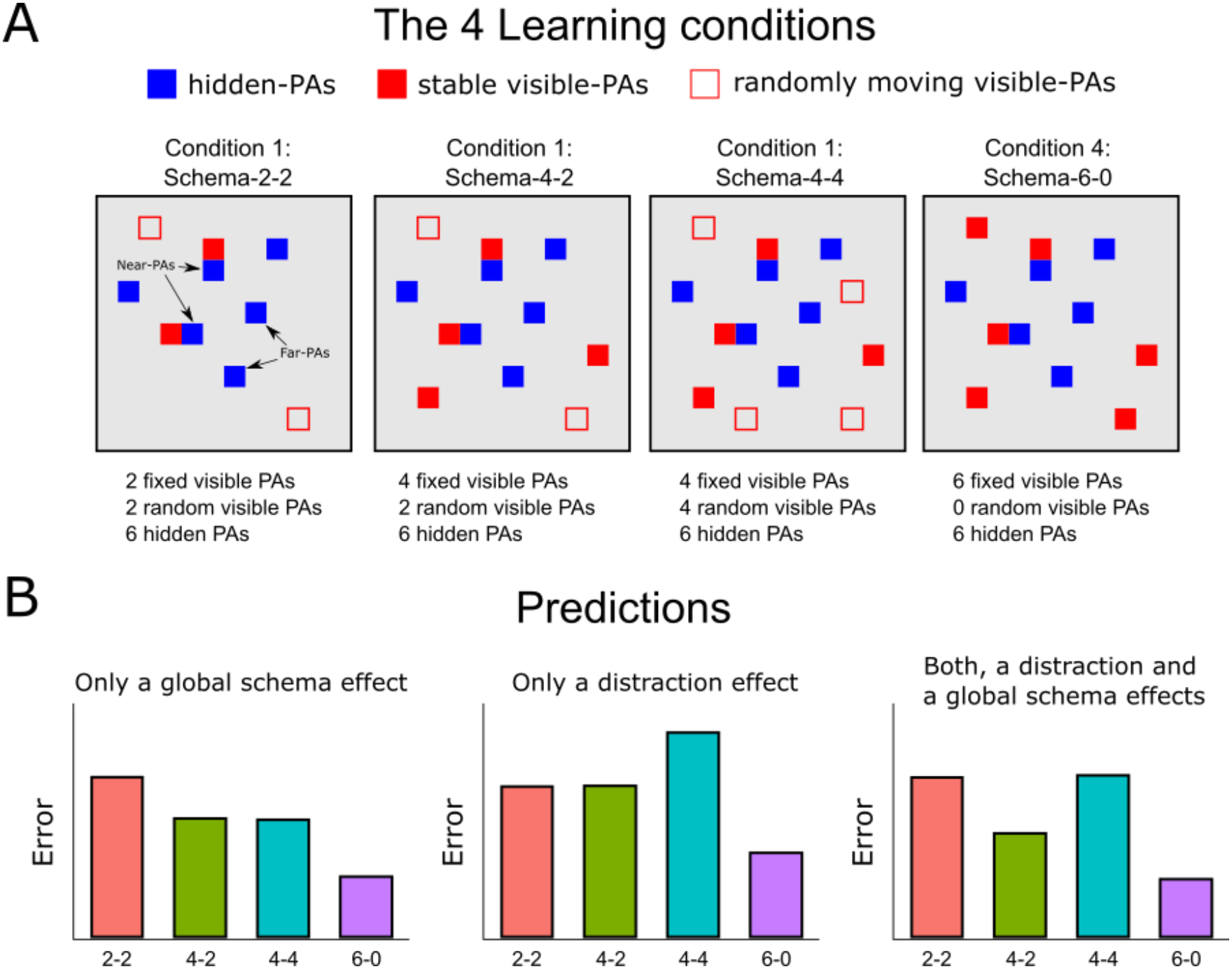
Experiment 2 learning conditions and predictions. *Note*. (A) The 4 learning conditions, involving varying numbers of fixed and randomly moving Existing-PAs. (B) Predictions for the “global influence” hypothesis, the “distraction” hypotheses, and a combination of the two.

### Isolating the global facilitatory effect of fixed Existing-PAs

According to the global influences hypothesis, having additional fixed Existing-PAs helps in learning New-PA locations, even if these Existing-PAs are not adjacent to New-PAs. Thus, two conditions that differ *only* in the number of far-away fixed Existing-PAs should show a difference in learning. To this end, we compared the following two conditions. In the Schema-2-2 condition, 2 Existing-PAs remained stable while 2 others randomly moved on every trial. The 2 stable Existing-PAs were adjacent to New-PAs (i.e. the Near-PAs). In the Schema-4-2 condition, 4 Existing-PAs remained stable while 2 randomly moved. Thus, the only difference between Schema-4-2 and Schema-2-2 conditions was in the extra 2

Existing-PAs in the Schema-4-2 condition. We expected better performance in the Schema-4-2 condition, and this comparison formed the first of the two primary contrasts for Experiment 2.

### Isolating the distracting effect of random Existing-PAs

Our third learning condition, the Schema-4-4, differed from Schema-4-2 only by having 2 extra randomly moving Existing-PAs. Thus, if random movement of PAs on every trial has a negative effect on learning, we would expect worse performance in Schema-4-4 versus Schema-4-2. This comparison formed the second primary contrast for Experiment 2.

### Replicating the Near-Far difference

We included a fourth condition that was identical to the Schema-C condition from Experiment 1, called Schema-6-0. All 6 Existing-PAs remained stable across trials. 2 New-PAs were adjacent to visible PAs while 2 were far away. This allowed us to replicate the Near-vs-Far finding from Experiment 1.

## Methods

### Participants

139 healthy young adult participants were recruited (66 females) from the prolific.co platform, aged 18-40 (M = 30.6, SD = 6), and paid £6/hour for their time, according to the Cambridge Psychology Research Ethics Committee protocol PRE.2020.018. Of these, 116 (55 females, 30 males) aged 18-40 (M = 30.66, SD = 5.89) passed the final quality and performance checks (see the <u>Quality checks</u> section below) to be included in the data analysis.

### Stimuli

The 2D board size parameters and PA objects chosen were same as for Experiment 1.

### Task design and procedure

#### Trial structure

The trial structure was identical to that of Experiment 1.

#### Learning conditions

There were 4 learning conditions (see Figure 5-A). As in Experiment 1, the participants had to find 6 New-PAs on each of the boards. The conditions differed by the number and type of Existing-PAs shown at the beginning of each trial:

1. Schema-2-2: 2 Existing-PAs remained fixed across trials while 2 others moved anywhere on the board.
2. Schema-4-2: 4 Existing-PAs remained fixed across trials while 2 others moved anywhere on the board.
3. Schema-4-4: 4 Existing-PAs remained fixed across trials while 4 others moved anywhere on the board.
4. Schema-6-0: All the 6 Existing-PAs remained fixed across trials. This condition was analogous to the first condition in Experiment 1 and was included to replicate the result with Near versus Far-PA difference.

As with Experiment 1, learning within each condition was broken up into two blocks, with each New-PA repeated 8 times. A small break was given between the blocks and learning conditions. Prior to the beginning of each learning condition, the participants were given instructions that showed the empty board where they would have to learn the New-PA locations, and separately shown all visible and New-PAs, which they were asked to name by typing in a text box.

#### PA arrangements

There were 4 pairs of arrangements of the visible and New-PAs: A, B, C, and D. The assignment of learning conditions (1 through 4, as described above) and PA-arrangements (A through D) is shown by an example sequence of participants P1-P4 (analogous to Experiment 1): P1 A1 B2 C3 D4 P2 A2 B3 C4 D1 P3 A3 B4 C1 D2 P4 A4 B1 C2 D3

#### Near versus Far-PAs

For each of the four conditions, we included two Near-PAs and two Far-PAs, similar to Experiment 1. This allowed for a replication of the Near-Far difference result of Experiment 1. The Far-PAs were at least five square-hops away from existing PAs, relative to the grid of 12-squares per dimension.

#### Practice trials

Similar to Experiment 1, practice trials involved finding New-PAs on two boards, one with stable Existing-PAs and one with some of the Existing-PAs moving randomly. At the end of each practice round, the participants had an option to re-read instructions and re-do the practice trials.

#### Debriefing

At the end of the experiment, the participants were asked whether they noticed the differences between the learning conditions, whether the Existing-PAs helped or hindered them in learning the New-PA locations, and whether they had any additional feedback.

### Quality checks

A participant was excluded if they failed any of the following post-experiment QC screenings:

- For each condition, check that the total number of missed trials OR trials with RT < 350ms were not more than 20%.
- Each break did not last for more than 10 minutes.
- Indication during the debriefing survey of not having understood the instructions or failed to follow them.
- Indication during the debriefing survey of having encountered any technical error that interfered with the study.
- Indication that they had display issues that interfered with proper conduction of the study, such as having to scroll to see the full board before making a response.

Performance-based exclusion criteria were the same as for Experiment 1.

### Data analysis

The preregistration document specifying our experimental manipulations, planned primary and secondary analyses and power calculation can be found here: https://osf.io/9xc3w. Any deviations from the preregistered plans are explained below.

#### Dependent variables

As with Experiment 1, the main dependent variable was the average Block 2 error. Data were log transformed to satisfy normality.

As with Experiment 1, as a secondary dependent variable we estimated the learning rates per condition and per participant. Only a 2-parameter model was used, given that this model was favoured for Experiment 1 (see Appendix):

- Model formula: *y* = *a* ∗ *e*^−*c*∗(*t*−1)^ where *y* is the error, *t* is the trial number, *c* is the learning rate, and *a* is the intercept.
- *a* and *b* will were bounded between 0 and maximum possible error, while *c* had an upper bound of 4.09 determined through the procedure described below.
- Determining the upper bound of learning rate *c*: We simulated hypothetical learning data across the 8 repetitions, starting with the maximum possible error (∼620 pixels) on the 1^st^ repetition and immediately dropping to an error of 10 pixels (to account for the motor error in responding with a mouse) on the 2^nd^ repetition. Fitting the 2-parameter model to such learning data resulted in the learning parameter estimate of *c*=4.09. This indicates that larger learning curve estimates will not provide substantially better fits to even a perfect learner scenario, but they would introduce skewness in the distribution of learning estimates.
- If a participant missed trials such that no data point could be calculated for the 1^st^ repetition of the PAs, the participant’s data were excluded.

#### Predicted outcomes and planned contrasts

The analysis and predictions below pertain to the combined Block 2 error rates on the 4 New-PAs in the centre of the board: the 2 Near-PAs and the 2 Far-PAs. The other 2 New-PAs that were close to the border were not analysed, since data from Experiment 1 showed ceiling effects on these PAs.

Figure 5-B depicts the relevant possible outcomes under different hypotheses. We predicted that the number of fixed items will have a facilitatory effect, while the number of random items will have a distracting effect (i.e. the 3^rd^ scenario in Figure 5). Thus, we predicted the following inequalities will hold for the Block 2 error in the following conditions:

- Contrast 1: Schema-2-2 > Schema-4-2, since Schema-4-2 has more fixed items.
- Contrast 2: Schema-4-4 > Schema-4-2, since Schema-4-4 has more random items. The difference scores were subjected to a Bayesian two-sided one-sample t-test.

#### Statistical analysis

As in Experiment 1, we used Bayes Factors to quantify evidence in support of alternate (H1) or null (H0) hypotheses.

#### Sample size and power calculation

As in Experiment 1, a sequential Bayesian design with maximal N was used. The initial n was set to 20, and BF_10_ and BF_01_ were calculated for the two contrasts outlined above. If for both contrasts, the Bayes factors exceeded the threshold of 6 (whether in support of H0 or H1) we stopped data collection. Batch size was set to 16, while maximum N was set to 116 valid participants. While we could have got an idea of the effect sizes from Experiment 1, the conditions in Experiment 2 were not directly comparable to those in Experiment 1 (e.g, in terms of the number of distractors), so we assumed a default medium effect size of Cohen’s d = 0.5, as in Experiment 1.

The maximum of N=116 was decided based on simulating “power” for supporting one of the three following possibilities (as schematically depicted on Figure 5):

1. Scenario 1: existence of a true medium sized effect (d_1_ = 0.5) for Contrast 1 and no effect (d_2_ = 0) for Contrast 2. This would support the hypothesis that only the fixed landmarks have a positive influence.
2. Scenario 2: no effect for Contrast 1 (d_1_ = 0), and a medium sized effect for Contrast 2 (d_2_ = 0.5). This would support the hypothesis that only the random landmarks have a distraction effect.
3. Scenario 3: existence of true medium sized effect for both Contrast 1 and Contrast 2 (i.e. d_1_ = 0.5 & d_2_ = 0.5).

For each of the above scenarios, we performed 10,000 simulations of our Bayesian sequential design. Table 2 below illustrates the frequencies of various outcomes from the simulations for Scenario 1, i.e. when d_1_ = 0.5 and d_2_ = 0. Note that Scenario 1 and 2 above are symmetrical, so our procedure has the same power to make the correct inference of existence of effects in both scenarios.

**Table 2.** Bayes Factor decision outcomes for 10,000 simulations under Scenario 1, i.e. when d_1_ = 0.5 and d_2_ = 0 Thus, we had 80% “power” to correctly support H1 for Contrast 1 when d_1_ = 0.5 and to correctly support H0 for Contrast 2 when d_2_ = 0. Likewise, we had 80% “power” to correctly support H0 for Contrast 1 when d_1_ = 0 and to correctly support H1 for Contrast 2 when d_2_ = 0.5.

| **For contrast 1 supports:** | **For contrast 2 supports:** | **Percent of simulations:** |
|---|---|---|
| **H1** | H0 | 80.0% |
| **H1** | Undecided | 17.6% |
| **H1** | H1 | 1.66% |
| **Undecided** | H1 | 0.01% |
| **Undecided** | H0 | 0.25% |
| **H0** | H0 | <0.01% |
| **Undecided** | Undecided | 0.39% |
| **H0** | H1 | <0.01% |
| **H0** | Undecided | <0.01% |
| **Total:** |  | 100% |

**Table 3.** Bayes Factor decision outcomes for 10,000 simulations under Scenario 3, i.e. d_1_ = 0.5 & d_2_ = 0.5: Thus, we had 99% “power” to correctly support H1 for Contrast 1 when d_1_ = 0.5 and H1 for Contrast 2 when d_2_ = 0.5.

| **For contrast 1 supports:** | **For contrast 2 supports:** | **Percent of simulations:** |
|---|---|---|
| **H1** | H1 | 98.7% |
| **H1** | Undecided | 0.6% |
| **Undecided** | H1 | 0.45% |
| **H1** | H0 | 0.14% |
| **H0** | H1 | 0.1% |
| **Undecided** | Undecided | 0.01% |
| **H0** | Undecided | <0.01% |
| **H0** | H0 | <0.01% |
| **Undecided** | H0 | <0.01% |
| **Total:** |  | 100% |

## Results

### No effect of either extra stable Existing-PAs or extra randomly moving Existing-PAs

As planned in our pre-registration document, the analysis reported below was run only on the 4 New-PAs on each board (i.e. the Near and Far-PAs combined).

Despite reaching our maximum N=116 valid participants, we obtained evidence in support of only one of our planned comparisons. Analysis of Block 2 scores (Figure 6-B) showed no difference between Schema-2-2 and Schema-4-2 conditions (two-sided Bayesian paired t-test, BF01 = 9.6, d = 0.01, in accordance with the local influence hypothesis. We did not find supporting evidence for the distraction effect when comparing Schema-4-4 with Schema-4-2, since the Bayes Factor was inconclusive (BF01 = 1.01, d = 0.2) despite Schema-4-4 having largest error numerically (Figure 6-B).

**Figure 6.**
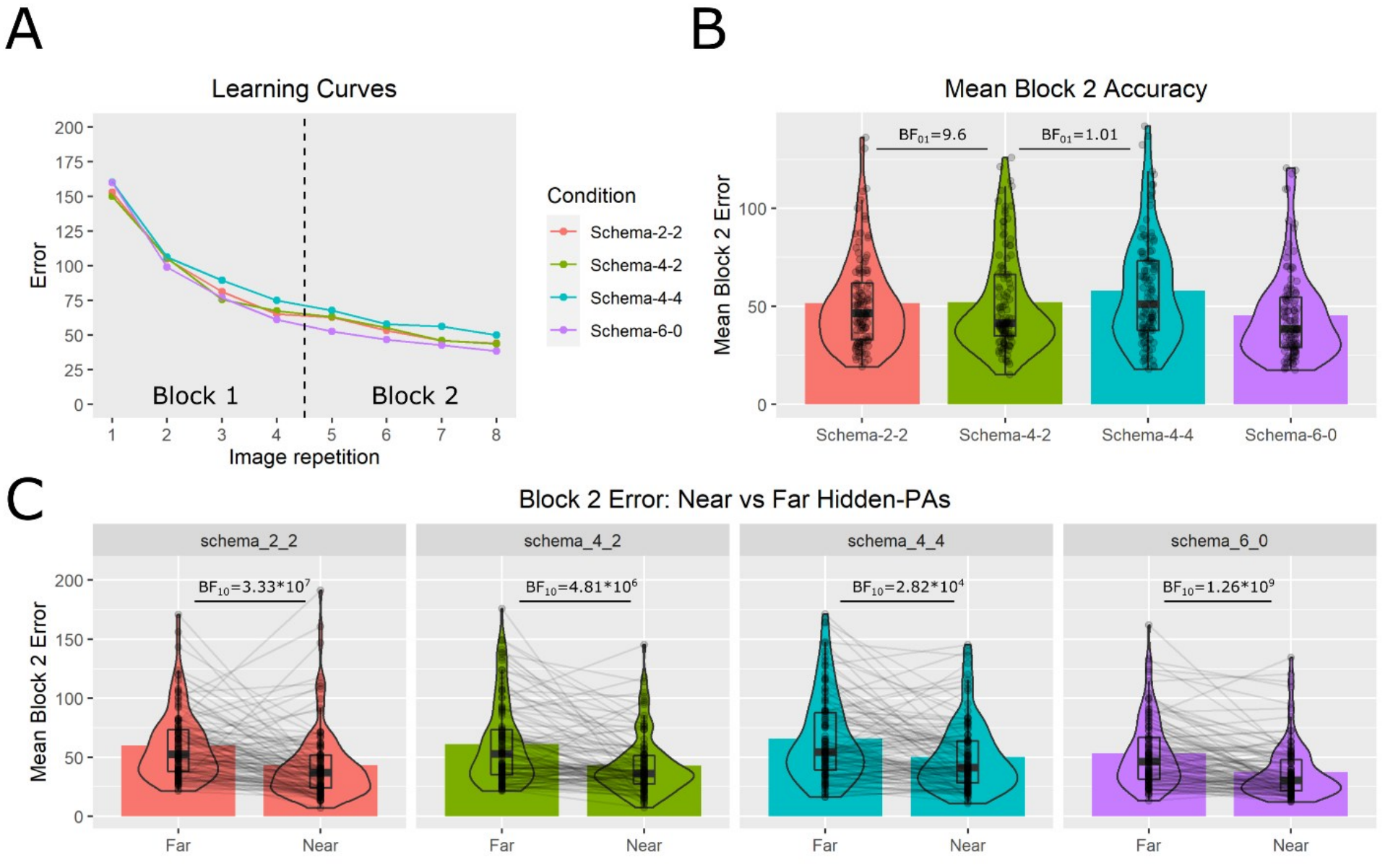
Experiment 2 results. Compare to Figure 5 for predictions. *Note*. (A) Average error across the 4 middle New-PAs showed consistent learning for all conditions. (B) Average Block 2 accuracy for the 4 middle New-PAs, for each condition. Heights of the bars represent within-group mean error. (C) Average Block 2 error between the Near-PAs and the Far-PAs, separately for each condition.

Analysis of learning rates for Schema-4-4 versus Schema-4-2 showed anecdotal evidence for an absence of an effect (BF01 = 5.60, d = 0.1), despite being numerically lowest in the Schema-4-4 condition (**Error! Reference source not found.** 4). As an additional exploratory analysis^5^, we compared the conditions for the overall error across both blocks, finding Schema-4-4 to have the largest error numerically, but the BF10 in support of existence of an effect between Schema-4-4 vs Schema-4-2 was anecdotal at 3.34, d = 0.25 (**Error! Reference source not found.**5).

Thus, we found evidence that additional Existing-PAs in Schema-4-2 did not help as compared to Schema-2-2, as predicted by the local hypothesis. However, we did not obtain conclusive evidence that having two additional randomly moving Existing-PAs in Schema-4-4 as compared to Schema-4-2 hurts performance in Block 2, although exploratory analysis of combined Blocks 1 and 2 Error rates showed anecdotal evidence in support of a difference. This is in contrast with the learning rate analysis, which showed anecdotal evidence in favour of an absence of an effect.

### Near-PAs show benefit over Far-PAs as before

The Schema-C condition in Experiment 1 showed better performance for Near-PAs than Far-PAs. Here, in an equivalent condition of Schema-6-0, we confirmed this effect (one-sided BF10 = 1.26x10^9^, d = 0.7). Figure 6-C shows that this effect was present for all four of our learning conditions, confirming the robustness of the finding (Cohen’s d effect sizes: Schema-2-2 = 0.63, Schema-4-2 = 0.59, Schema-4-4 = 0.48).

## Discussion

In Experiment 2, we showed that having additional stable Existing-PAs does not influence performance if these Existing-PAs are not directly neighbouring the to-be-learned New-PAs. We also replicated the Near-Far difference of Schema-C condition in Experiment 1; indeed, the Near advantage was found in all learning conditions. Regarding the distraction hypothesis, we found conflicting evidence when analysing averaged error versus learning rates. Although learning rate analysis showed anecdotal evidence for a lack of an effect and the data from our main dependent variable of Block 2 Error was inconclusive, the combined error across both blocks anecdotally supported presence of an effect, suggesting that distraction might have impacted early stages of learning too (i.e. in Block 1; see Figure 6-A). Existence of an effect would indicate that performance was impaired by the movement of Existing-PAs, which would be in line with the results of Experiment 1 where performance for Near-PAs in the Schema-L condition was worse than for Near-PAs in the Schema-C condition, and performance in the Random condition was worse than the No-Schema condition. It is possible that the presence of at least 2 moving Existing-PA locations is sufficient to distract participants, but adding another 2 does not increase distraction further. We further elaborate on our results from the two experiments in the General Discussion.

### General Discussion

There is considerable interest in the recent human and rodent literature as to how possessing a schema might benefit learning of new stimulus-location associations, with the assumption that a schema reflects an existing set of spatial relationships, which can be used as a scaffold for incorporating new information (Farzanfar et al., 2022; Ghosh & Gilboa, 2014; Gilboa & Marlatte, 2017; McClelland, 2013; Tse et al., 2007, 2011; Van Kesteren et al., 2012; van Kesteren et al., 2013; Wang et al., 2012). However, previous studies finding evidence for this schema-benefit may have an alternative explanation in terms of the facilitatory effect of the nearest landmark only. These landmarks could be stored independently, without needing to represent spatial relationships between them (i.e. without needing to invoke the concept of a schema).

The schema-benefit is normally established by contrasting conditions in which a number of stimulus-location paired-associates (PAs) are consistent across trials, relative to conditions in which they are inconsistent; for example, when the stimulus-location mappings are shuffled across trials by permuting stimuli across the same locations. The PAs have been flavour-place associations for rats finding food in an arena (e.g. Tse et al., 2007), or object-location associations for humans viewing 2D grid board on a computer screen (Guo & Yang, 2020, 2022; Van Buuren et al., 2014). The “existing PAs” are, not surprisingly, learned better in the consistent than inconsistent condition, and assumed to result in a better schema at the end of learning. What is more interesting is how quickly a novel set of PAs (the “new PAs”; equivalent across conditions) are learned as a function of whether the previous PAs were consistent or inconsistent. The highly replicable finding is that the new PAs are learned better or faster after the consistent condition than inconsistent condition.

However, the new PAs in these studies were typically close to the existing PAs. Another possible explanation for the benefits of the consistent condition is that participants represent the existing PAs independently (without representing their relationship to each other) and encode new PAs in relation to the nearest existing PA only (e.g., “the new cafe is to the left of where I know the pub was”). We call this the “local landmark” hypothesis. In this case, new PAs should be learned better the closer they are to an existing PA. We call this a “local” effect, as distinct from the idea that new PAs are coded “globally” with respect to multiple existing PAs, as predicted by a schema.

### Evidence favouring local landmark hypothesis

Across two experiments in which human volunteers tried to learn associations between pictures of common objects and their location within a 2D grid on a computer screen, we found several results that favour the local landmark hypothesis over the schema hypothesis. Firstly, in the schema-consistent conditions of both experiments, new object-location PAs that were adjacent to an existing one (Near-PAs) were learned faster than those with no adjacent landmarks (Far-PAs). This does not refute the presence of a schema (since proximity to the elements of a schema could still benefit use of that schema), but it does support the local landmark hypothesis. Perhaps more difficult for the schema hypothesis is a second, exploratory finding from Experiment 1, when we compared our consistent condition (Schema-C) with a condition with no existing PAs (our No-Schema condition). We found evidence (using Bayes Factors) in favour of equivalent learning of Far-PAs across the Schema-C and No-Schema conditions, suggesting that there was no benefit of existing PAs that were distal to the new PA. This was despite the fact that there was overwhelming evidence that Near-PAs were learned better in the Schema-C condition than in the equivalent New PAs in the No-Schema condition. This pattern is again consistent with the local landmark hypothesis, but more difficult for the schema hypothesis, unless it is assumed that New PAs obtain absolutely no benefit from existing PAs when they are beyond a certain distance from the nearest existing PA.

A clearer prediction of the schema hypothesis is that learning of Near-PAs would be impaired if some of distal, Existing-PAs are shuffled, such that there is no global consistency anymore. We tested this in our Schema-L condition, in which four of the six existing PAs were shuffled across trials. Importantly, the existing PA adjacent to the New PA for the Near-PAs was not one that was shuffled. Thus the local landmark hypothesis predicts that Near-PA performance will be unaffected (i.e., equivalent across Schema-C and Schema-L conditions), whereas the global schema hypothesis predicts that performance will be worse in the Schema-L condition, even for Near-PAs, because no schema, or only a weak schema, can be learned in the Schema-L condition. Our planned comparison confirmed the latter, i.e., that Near-PAs were learned worse when the non-adjacent PAs changed in the Schema-L condition, providing support for the schema hypothesis.

However, there is an alternative explanation of this finding of impaired learning of Near-PAs in the Schema-L condition. The Schema-L condition involved shuffling four PAs every trial, immediately before the New PA appeared (see later for further discussion of differences between our paradigm relative to previous ones). This could have distracted participants, reducing the attention they gave to the New PAs (regardless of whether near or far from existing PAs). Indeed, this distraction was reported by participants, and would also explain why performance was worse in our Random condition than No-Schema condition in Experiment 1. This potential confound was addressed in our Experiment 2, where we manipulated the number of existing PAs that moved each trial and the number of existing PAs that were fixed (consistent) across trials. Unfortunately the evidence was ambiguous over whether increasing the number of moving (inconsistent) existing PAs from two to four impaired performance, as the distraction hypothesis predicts. This may be because two moving PAs was sufficient to cause distraction, and moving more than two did not increase distraction further. This is consistent with the finding that performance was best in the condition with no moving PAs (a condition that replicated the Schema-C condition from Experiment 1). While the latter could also be explained by the fact that this condition had the largest number of fixed PAs, we found evidence that increasing the number of fixed PAs from two to four did not improve performance. Indeed, the lack of an effect of the number of fixed PAs (which should improve the richness of any schema based on global spatial relationships between its elements) on the Near-PAs in Experiment 2 is inconsistent with the schema hypothesis, but again consistent with the local landmark hypothesis (since there was always an existing PA adjacent to a new, Near-PA).

Thus in summary, the full pattern of data from both experiments can be better explained by the local landmark hypothesis, plus the additional assumption that changing at least two existing PAs in our paradigm can impair performance just by reducing attentional resources available for encoding new PAs. For the schema hypothesis to explain our data, it would need to assume 1) new PAs closer to any element of a schema are encoded better than those further away, 2) new PAs that are far enough away do not benefit from a schema at all, and 3) two fixed PAs are sufficient to form a schema, since there was no detectable benefit of having 4 PAs fixed (in Experiment 2).

### Differences in current paradigm relative to previous ones

One important difference between our paradigm and previous ones is that participants did not learn the schema PAs in a separate schema-learning stage, which was often previously done over several days. In our paradigm, any schema was learned across trials within the same session (day). Our intermixing of learning and testing within each trial is potentially more efficient. This design choice was driven by pragmatic goals of having a fast and an efficient single-session study for online testing. However, it is possible that schema (in the sense of spatial relationships between multiple elements) need more extensive training to develop, possibly with overnight consolidation. The repetition of existing PAs across trials in our paradigm (at least Schema-C and Schema-L conditions) was sufficient to cause some learning, in that Near-PAs did benefit, but it is possible that local landmark learning is an early, fast stage of schema learning, which is augmented by learning of spatial relationships between existing PAs after more extensive training.

Furthermore, we showed the schema PAs at the beginning of each trial, making them directly available for the participants to scaffold their new knowledge. One downside of this however is the distraction confound described above, i.e, that any movements in existing PAs might have distracted the participants from encoding the subsequent appearance of a new PA. Thus, re-introducing a separate schema-learning stage, perhaps performed on previous days, would be one way for future experiments to control for the confounding effects of distraction, potentially increase the strength of schema, while retaining our Near versus Far manipulations to test for local versus global effects.

### Locations or Object-Location associations?

The “Inconsistent” conditions of most previous studies involved shuffling of the objects across locations, such that the same locations were used, but the stimuli paired with those locations were permuted across trials. This means that any difference between the consistent and inconsistent conditions does not reflect learning of the locations alone (but requires learning of associations between other stimuli, like flavours or objects, and those locations).

However, in Experiment 1, learning in our consistent (Schema-C) condition was not different from that in our inconsistent (Schema-IC) condition. This means that, in our paradigm, simple knowledge of PA locations was sufficient to drive learning, with no additional benefit gained from the stable object-location pairings in the Schema-C condition. Indeed, this knowledge of PA locations in the Schema-IC condition was sufficient to produce the same Near-Far difference as in the Schema-C condition. These results conflict with those from previous studies that have found large differences in learning between such consistent and inconsistent schema conditions (Guo & Yang, 2020, 2022; Tse et al., 2007; Van Buuren et al., 2014). This discrepancy could again be explained by a lack of a separate schema-learning stage in our design: It is possible that, over short time-scales, only the location information is encoded ignoring the object identity, while if training is extended over a longer period, the stability of object-location pairings exerts an additional benefit over and beyond the mere location knowledge. Future studies with a separate learning stage should also compare Near vs Far performance across conditions with consistent vs inconsistent object-location mappings.

## Conclusion

Research on schemas has long demonstrated their beneficial effects on subsequent learning of consistent information. Exploration of the neural/computational mechanisms underlying these psychological processes was initiated with rodent and human paradigms, where schemas were experimentally induced and subsequent learning was examined. We have argued that these paradigms have not yet sufficiently shown that the elements of purported schemas are encoded as an interconnected network of knowledge. Instead, it is possible that each element is independently encoded, and facilitates learning of consistent information only within its local neighbourhood. We presented two experiments that have attempted to disentangle such local versus global effects of associative knowledge elements, and found that learning is faster when close-by elements act as landmarks, with no evidence to support that far-away elements still exert a facilitatory effect from a distance. While these findings may not completely rule out the use of schema, and may reflect differences in our paradigm relative to previous ones, we argue that the independent “local landmark” hypothesis is a simpler explanation of previous findings that needs to be ruled out first, before claiming that stimulus-location learning is facilitated by a schema.

## Declaration

### Funding

Funding This work was supported by the UK Medical Research Council (SUAG/046 G101400). L. Bokeria’s PhD studentship was funded by the Gates Cambridge Trust. D. Guo is supported by the Volkswagen Foundation through the project “From Machine Learning to Machine Teaching (ML2MT) – Making Machines and Humans Smarter,” as well as the ‘Focus A/B’ program of the Goethe Research Academy for Early Career Researchers (GRADE).

## Conflicts of interest/Competing interests

The authors declared no conflicts of interest with respect to the authorship or the publication of this article.

## Ethics approval

This study was performed in line with the principles of the Declaration of Helsinki. Approval was granted by the Cambridge Psychology Research Ethics Committee (protocol PRE.2020.018).

## Consent to participate

Informed consent was obtained from all individual participants included in the study.

## Consent for publication

Not applicable.

## Availability of data and materials

All data for this publication is available on GitHub: https://github.com/LevanBokeria/schema-local-global-effects

Both experiments were pre-registered: for experiment 1 - https://osf.io/2znw5, experiment 2 - https://osf.io/9xc3w

## Code availability

All code for this publication is available on GitHub here: https://github.com/LevanBokeria/schema-local-global-effects

## Authors’ contributions

Not applicable.

## Acknowledgements

For the purpose of open access, the authors have applied a Creative Commons Attribution (CC BY) licence to any Author Accepted Manuscript version arising from this submission.

## Footnotes

^1^The pre-registration originally planned to compare Random with Schema-L condition. However, because these two conditions differ in both the number of randomly moving Existing-PAs *and* stable Existing-PAs, any difference in performance could be due to either distraction or global effect of extra stable landmarks.

^2^In our pre-registration, we planned to use a one-sided test for Contrast 2 as well. However, support for the null in a one-sided test could be due to absence of an effect or presence of an effect in the opposite direction. Therefore, to support a possible absence of an effect more appropriately, we report the results of a two-sided one-sample t-test for Contrast 2.

^3^This secondary comparison was not part of the original preregistered plan.

^4^This analysis was not planned and is not part of the pre-registration. However, it is particularly suited to testing effects of far-away Existing-PAs without any distraction confounds, so we report it as exploratory analysis.

^5^Not pre-registered.

## Notes

### Competing Interest Statement

The authors have declared no competing interest.

