## supplementary data for "Local vs Global Effects of Schemas on Learning of New Object-Location Paired-Associates"

### Appendix

#### Supplementary Figure 1

Comparison of the 2-parameter and 3-parameter models.

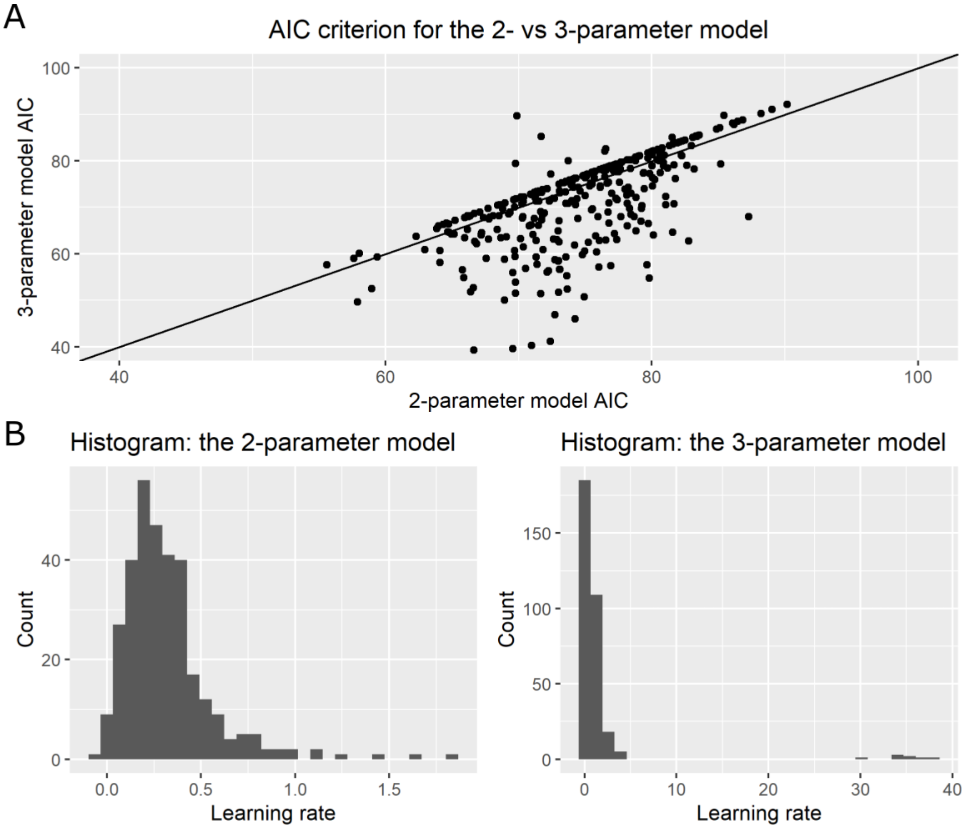



*Note*. Each model was fit separately to the averaged PA data of each learning condition for each participant. (A) AIC value scatterplots for 2 vs 3 parameter models. Each dot is a participant. Black line is a 45 degree line. Analysis showed that for the majority of participants and conditions (171 vs 154), the 3-parameter model outperformed the 2-parameter model. (B) Histogram of learning rate $c$ estimates for the 2-parameter model (Left) and the 3-parameter model (Right). Estimates from the 3-parameter model were noisier as shown by large outlier values in the histogram distribution of learning rate estimates. Therefore, we decided to go with the 2-parameter model for our data analysis[1].

**Supplementary Figure 2**

**The 2-parameter model estimates for learning rates for Experiment 1.**

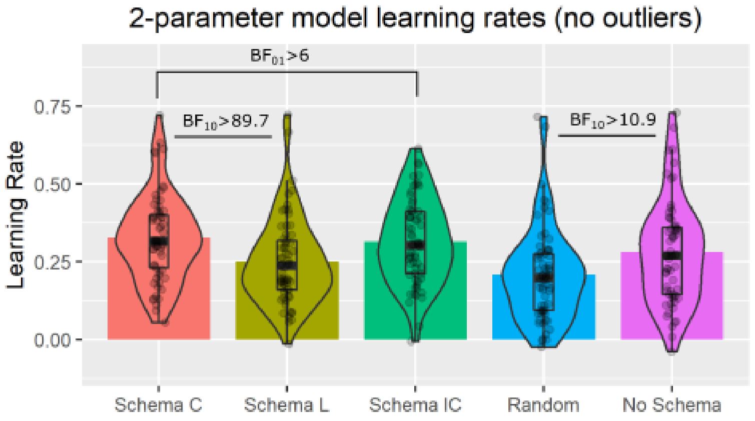


***Note*. Heights of the bars indicate mean values.**

**Supplementary Figure 3**

**The 2-parameter model estimates for Near vs Far-PA learning rates for Experiment 1.**

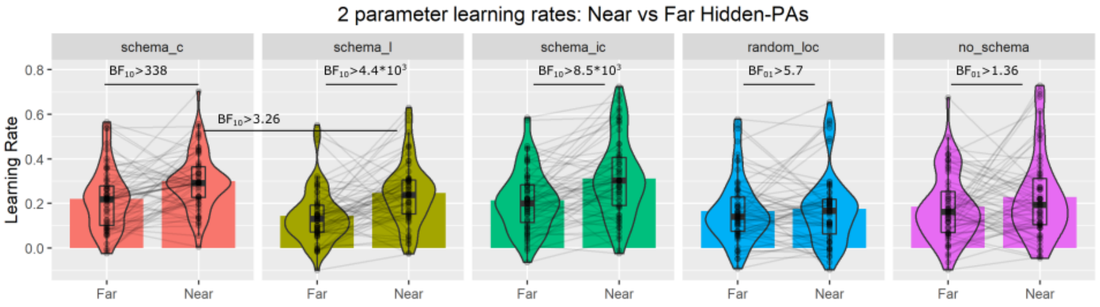


***Note.* Heights of the bars indicate mean values.**

**Supplementary Figure 4**

2-parameter model learning rate estimates across conditions for Experiment 2.

---

[1] A deviation from our pre-registration.

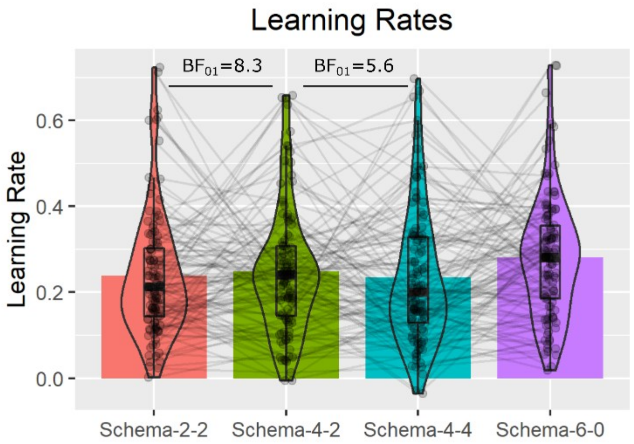


***Note.* Heights of the bars represent mean values.**

**Supplementary Figure 5**

**Combined Block 1 and Block 2 error for the 4 conditions of Experiment 2.**

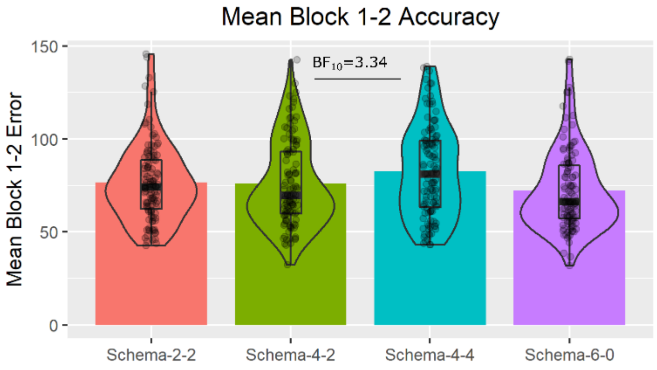


***Note.* Heights of the bars indicate mean values.**
